# Learning curves for phage infection prediction on fixed bacterial strain panels

**DOI:** 10.64898/2026.12.23.776328

**Authors:** Jonas Fernbach

## Abstract

How much does infection prediction improve as more phages are assayed against a fixed panel of bacterial strains? We compared 6-mer composition with frozen Nucleotide Transformer 50M, Evo 1 and Evo 2 embeddings across four public panels comprising 447 phage records, 433 distinct genome sequences and 115,576 binary labels derived from source assays. We held out groups of related phages and compared all four representations using the same predictor. From the smallest to the largest training size, pooled ROC-AUC rose for all four representations on three panels. On the *Escherichia* panel at the largest training size, 6-mers had a higher observed pooled ROC-AUC than the strain-susceptibility baseline (0.779 versus 0.691). When strains were ranked separately for each held-out phage, the baseline had the higher observed mean ROC-AUC (0.775 versus 0.754). When phages were ranked for a fixed strain within a fold, all four representations had mean ROC-AUC above 0.5 on three panels. Only folds with both outcomes for that strain contributed. Frozen Evo 2 showed no consistent advantage over 6-mers. On *Escherichia* at the largest training size, the pooled ROC-AUC difference (Evo 2 minus 6-mers) was *−*0.051 (descriptive 80% interval [*−* 0.085, *−* 0.009]). Pooled performance alone does not establish how well a model ranks strains for a given phage.

## 1 Introduction

Whether a phage produces a positive assay result can vary among strains of the same bacterial species. Published interaction matrices document this variation across many phage–strain pairs [1, 2, 3, 4]. We study predictions for held-out phages on a fixed panel of previously assayed strains. Each additional training phage contributes a genome and a vector of measured outcomes across the same panel.

Pretrained DNA foundation models offer alternatives to short-word composition features [5, 6, 7], but their downstream utility depends on what a frozen genome representation preserves and what a supervised predictor can extract from limited labels. Measured learning curves reveal how ranking changes as labelled phages accumulate and whether a foundation-model representation gains relative to classical composition over the accessible range.

We asked how ranking performance changes with the number of labelled phages and whether frozen Evo 2 embeddings consistently outperform 6-mer composition. We use *Escherichia*, which has the most positive observations, as the primary panel for reporting and present the same comparisons for Vibrionaceae and two *Klebsiella* panels. Our primary measure pools phage–strain pairs. We also examine two distinct questions. How well are strains ranked for a given phage? How well are held-out phages ranked for a given strain?

## 2 Materials and methods

### 2.1 Published interaction panels

We analyzed four published panels separately (Fig. 1). Each retained phage record has a binary label for every strain in its panel. A positive label denotes a positive result under the source assay definition. A negative label denotes a measured pair without such a result. In particular, a positive spot test does not by itself establish productive infection [3, 10]. We excluded unknown outcomes and did not impute cross-panel labels.

**Figure 1.**
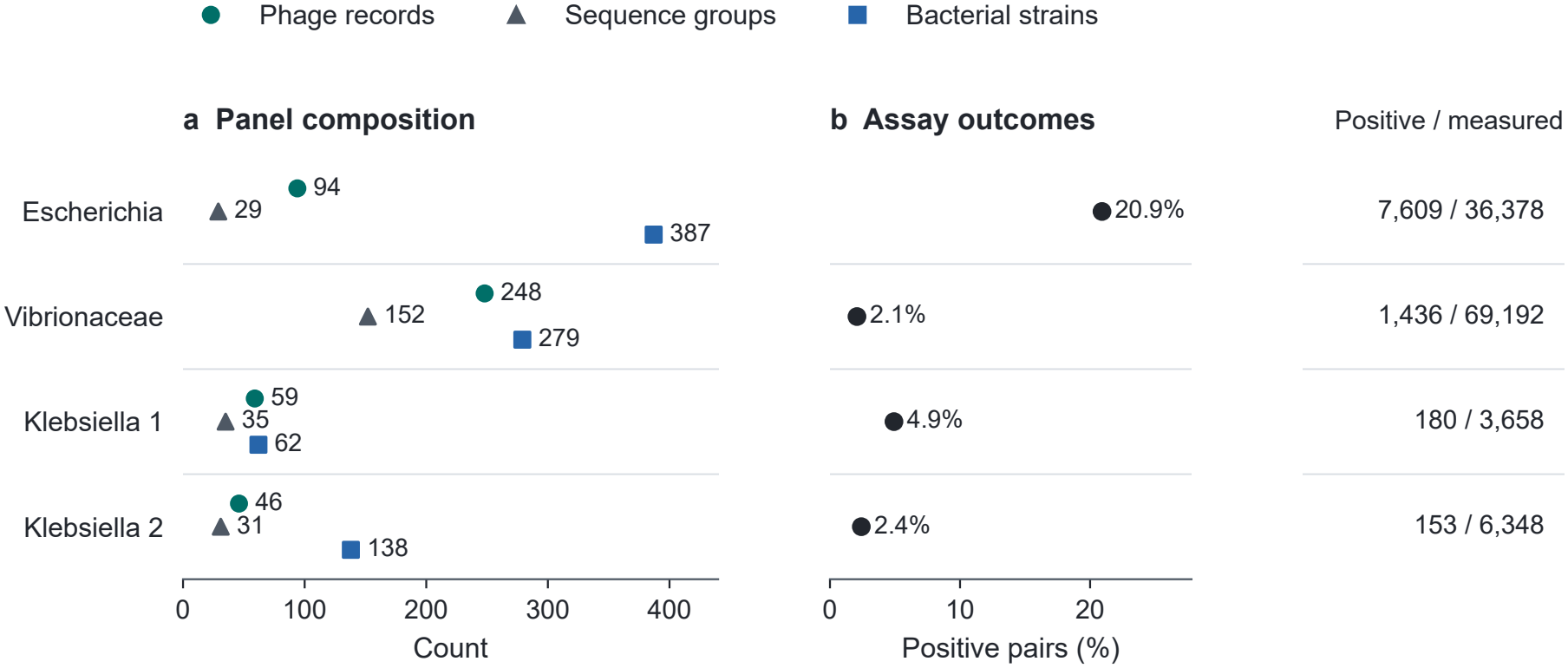
Composition of the four published phage–host panels. a, Counts of phage records, sequence groups used for splitting, and bacterial strains. The 447 phage records represent 433 distinct exact sequences across panels. b, Proportion of measured outcomes that were positive. Across all cohorts, 9,378 of 115,576 measured pairs were positive.

For *Escherichia*, we checked the GenoPHI labels against the original Gaborieau assay matrix [1, 4]. Among 402 strain columns for 94 phages, 15 columns contained missing original measurements. Removing those columns left 387 strains and no disagreements with the original outcomes among retained pairs. For Vibrionaceae, we used the full 248-phage by 279-strain matrix from Kauffman et al. [2]. These strains had been selected for susceptibility to at least one of the tested phages.

The two *Klebsiella* panels represent different experimental collections distributed together through PhageHostLearn [3, 8]. We use the GenoPHI cohort numbering [4]. Cohort 1 comprises 59 phages and 62 strains from the Ferriol-González collection [9]. Cohort 2 comprises 46 phages and 138 strains from the Beamud collection [10]. For both panels, the retained GenoPHI labels agreed with the PhageHostLearn deposit when assay values greater than zero were coded as positive.

For cohort 2 we used the full measured matrix (153 positives among 6,348 pairs). Beamud et al. excluded 29 pairs used for initial phage isolation to reduce selection bias and reported 124 positives among 6,319 pairs in their analysis [10]. The full matrix includes isolation pairs, so estimates for this panel may reflect selection bias.

The 447 phage records represent 433 distinct genome sequences. All 14 redundant records occur within panels (five in *Escherichia* and nine in Vibrionaceae). No exact sequence was shared across panels. We retained each record as a separate observation while keeping identical sequences together in the supervised splits.

### 2.2 Sequence representations and predictors

We compared 6-mer composition (square-root-transformed relative frequencies of 2,080 reverse-complement-canonical 6-mers) with frozen genome embeddings from the 50-million-parameter multispecies Nucleotide Transformer v2 (NT-50M, `last_hidden_state`) and the public seven-billion-parameter Evo 1 (`evo-1-8k-base, layer norm`) and Evo 2 (`evo2_7b_base`, intermediate layer `blocks.28.mlp.l3`) checkpoints [5, 6, 7]. Multi-contig sequences were joined with single ambiguous N characters before feature extraction, and the 6-mer representation excluded words containing ambiguous bases. Each frozen DNA model processed disjoint 6,000-nucleotide windows in both genome orientations (recursively split in half for NT-50M if tokenized length exceeded 2,048 tokens). Per-window representations averaged token or base activations (excluding special and padding tokens for NT-50M), were combined across windows and both strands by nucleotide-length weighting, and were normalized to unit Euclidean length. The NT-50M vector had 512 dimensions and the Evo vectors had 4,096 dimensions each. Model weights, layer choices and feature extraction were fixed before evaluating any training subsets.

Within each cohort we used the same radial-basis-function kernel-ridge regression model for each representation, with a separate output for each bacterial strain. Pairwise squared Euclidean distances between training phages were scaled by their median positive training distance, the resulting Gaussian kernel matrix was centered using training-set statistics, and the ridge penalty was fixed at *α* = 0.1 without representation-specific hyperparameter tuning. The host-only baseline assigned every held-out phage the observed positive fraction for each strain in its corresponding training subset. The sequence model estimated a correction to these training-set host means. Outputs were evaluated as ranking scores.

### 2.3 Grouped learning curves and evaluation

Within each cohort, we defined phage sequence groups as connected components under a sketch-based distance threshold of *≤* 0.05, using a Mash-style distance derived from canonical 21-mer sketches (bottom 2,048 SplitMix64 hashes) [11]. Because identical sequences have distance zero, all within-panel duplicates were assigned to the same sequence group and never split across training and test folds. We used five repeats of five-fold group cross-validation, with balanced fold assignment by phage count and random tie-breaking. Within each fold and repeat, we drew three series of nested subsets of training groups at 6.25%, 12.5%, 25%, 50%, 75% and 100% of the available groups. Fractions were rounded to whole groups, with a minimum of one group. Test groups were fixed across sizes and matched across representations. For each training fraction, we plotted the mean number of phage records used per fit on the horizontal axis of the learning curve. The 7,200 fits count all fitting operations across cohorts, representations, repeats, folds, draws and sizes. At the 100% fraction, all three draws used the same training groups within a fold and gave identical metrics within each repeat. The 15 values at that endpoint thus reduce to five repeat-level summaries of the same panel.

Our primary metric was the area under the receiver operating characteristic curve (ROC-AUC) for pooled out-of-fold predictions. For each cohort, training fraction, repeat and draw, all held-out phage–host scores from the five folds were pooled before calculating the metric. The reported point at each fraction is the mean over the repeat/draw combinations. We also calculated pooled average precision (AP) to reflect the ranking of positives in panels with different positive prevalence [12]. Macro phage ROC-AUC averages the ROC-AUC computed across the host panel for each phage with both outcome classes. Macro phage AP includes phages with at least one positive. The macro metrics give equal weight to eligible phage records. The curve-level bootstrap used 300 replicates. Each replicate selected one repeat and subset draw, resampled held-out sequence groups with replacement and carried all their pair labels along together across sizes.

A follow-up analysis used the saved scores to compare Evo 2, 6-mers and their common host-only baseline on matched predictions. For all 360 combinations of cohort, repeat, draw and training fraction, we recomputed pooled ROC-AUC and AP for all three score sets. The paired point estimates average the 15 matched repeat/draw combinations at each size. Each of 300 paired bootstrap replicates per cohort selected a common repeat and draw and resampled whole phage sequence groups. All hosts within a group received the same weight, and the same group weights were used for each representation and training size. We estimated differences at the largest size and changes in those differences from the smallest to the largest size. The paired 80% intervals span the 10th to 90th percentiles of the bootstrap replicates and describe variation conditional on the observed panels and saved fits. They do not quantify uncertainty across new panels.

In a second follow-up, we assessed the ranking of held-out phages for each strain within a fold. A fold–strain combination was eligible only if both outcome classes occurred among its held-out phages. We averaged ROC-AUC with equal weight across eligible combinations within each repeat and draw, then averaged those means. A strain could contribute in several folds or in none. The host-only score is constant within each such combination, giving ROC-AUC 0.500 by construction.

## 3 Results

### 3.1 Observed changes with training size

At the largest training fraction, the mean number of phages per fit was 75.2 for *Escherichia*, 198.4 for Vibrionaceae, and 47.2 and 36.8 for *Klebsiella* cohorts 1 and 2, respectively. Mean pooled ROC-AUC rose from the smallest to the largest size for all four representations on the *Escherichia*, Vibrionaceae and second *Klebsiella* panels (Fig. 2). In *Escherichia*, 6-mers rose from 0.593 to 0.779, while Evo 2 rose from 0.592 to 0.728. The Evo 2 curve on this panel was between 0.725 and 0.728 across the three largest fractions. In *Klebsiella* cohort 1, Evo 1 and Evo 2 had their highest observed means at the 50% fraction (0.547 and 0.549) and declined to 0.495 and 0.494 at the largest size. The observed patterns therefore included both gains and nonmonotone behavior.

**Figure 2.**
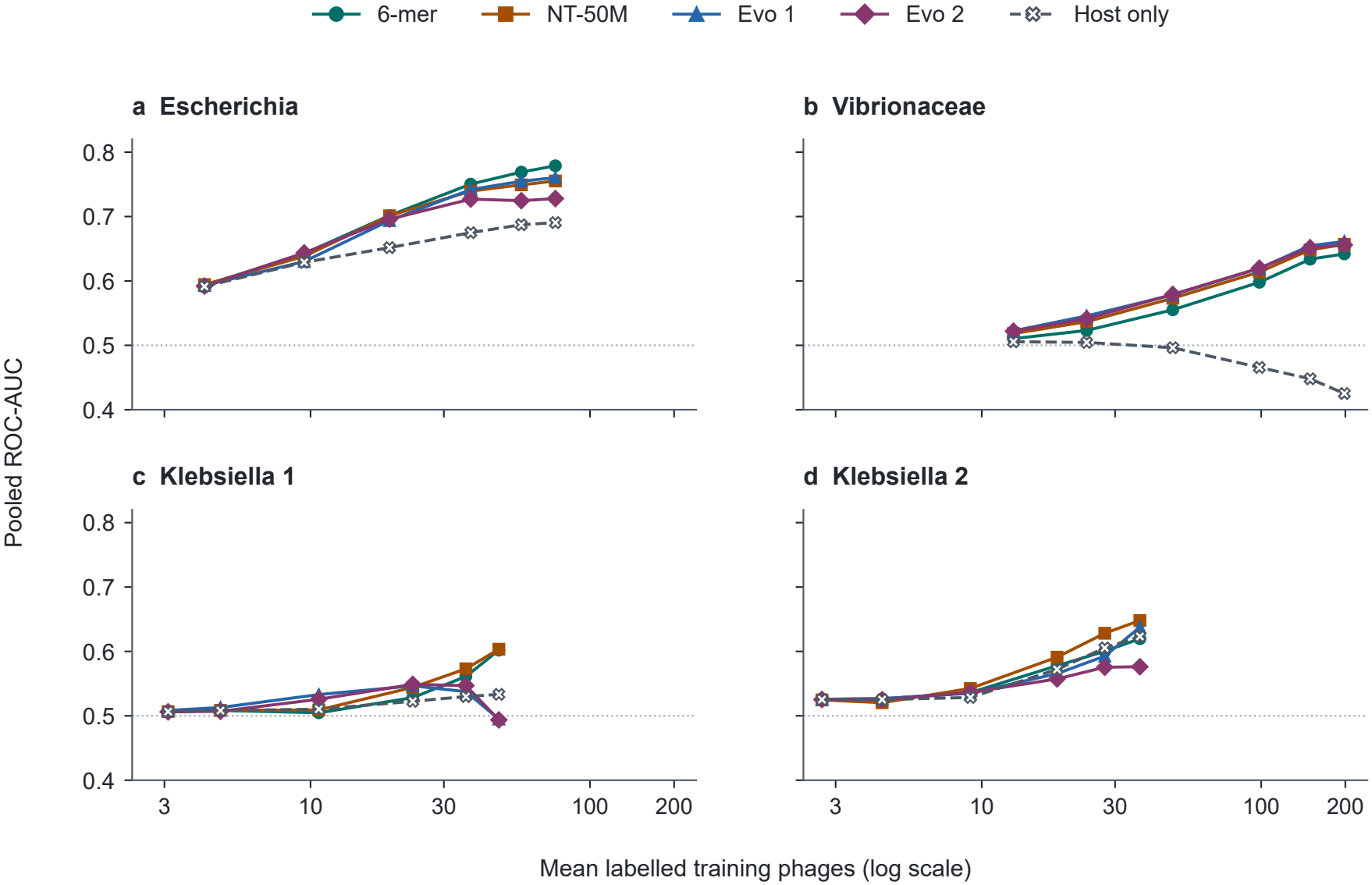
Observed infection-prediction learning curves on four fixed bacterial panels. Each point gives the mean pooled out-of-fold ROC-AUC at one training fraction. Lines connect measured training sizes along a logarithmic axis. The dashed curve uses only training-set host infection frequencies. The dotted line marks ROC-AUC 0.50.

### 3.2 Pooled performance across held-out pairs

At the largest training fraction, the representation with the highest pooled ROC-AUC varied by cohort (Fig. 3). Frozen Evo 2 had a lower pooled ROC-AUC than both NT-50M and Evo 1 in all four panels. In the follow-up comparison of matched predictions, the largest-size Evo 2 minus 6-mer ROC-AUC difference on the *Escherichia* panel was *−*0.051, and the gap changed by *−* 0.050 from the smallest to the largest size (Fig. 4). Both descriptive 80% intervals lay below zero ([*−*0.085, *−* 0.009] and [*−*0.084, *−* 0.007]). The corresponding AP difference was *−*0.039 ([*−* 0.083, +0.003]). In Vibrionaceae, the largest-size ROC-AUC difference was +0.014 ([*−* 0.018, +0.039]) and the change across sizes was +0.002 ([*−* 0.029, +0.026]). In *Klebsiella* cohort 1, the matched ROC-AUC difference was *−* 0.108 ([*−* 0.258, +0.053]) and the AP difference was *−* 0.028 ([*−*0.070, +0.007]). In *Klebsiella* cohort 2, the matched ROC-AUC difference was *−* 0.043 ([*−* 0.106, +0.022]), while AP favored 6-mers by 0.045 (Evo 2 minus 6-mer interval [*−*0.077, *−* 0.015]). The evaluated range showed no consistent widening advantage for Evo 2.

**Figure 3.**
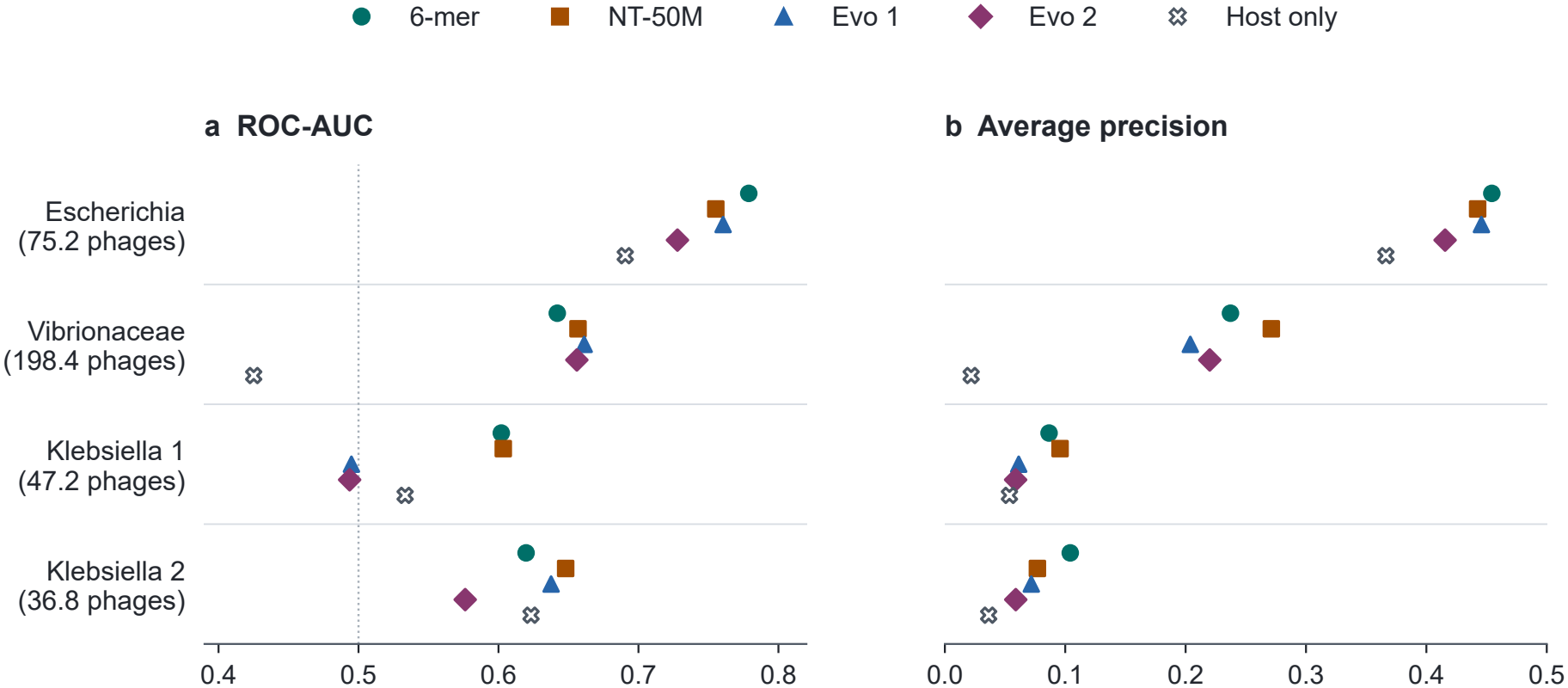
Observed performance at the largest training fraction. a, Mean pooled ROC-AUC. The dotted line marks ROC-AUC 0.50. b, Mean pooled average precision. Parentheses give the mean number of phage records per training fit. Points are offset vertically to distinguish the four representations and the host-only baseline within each panel.

**Figure 4.**
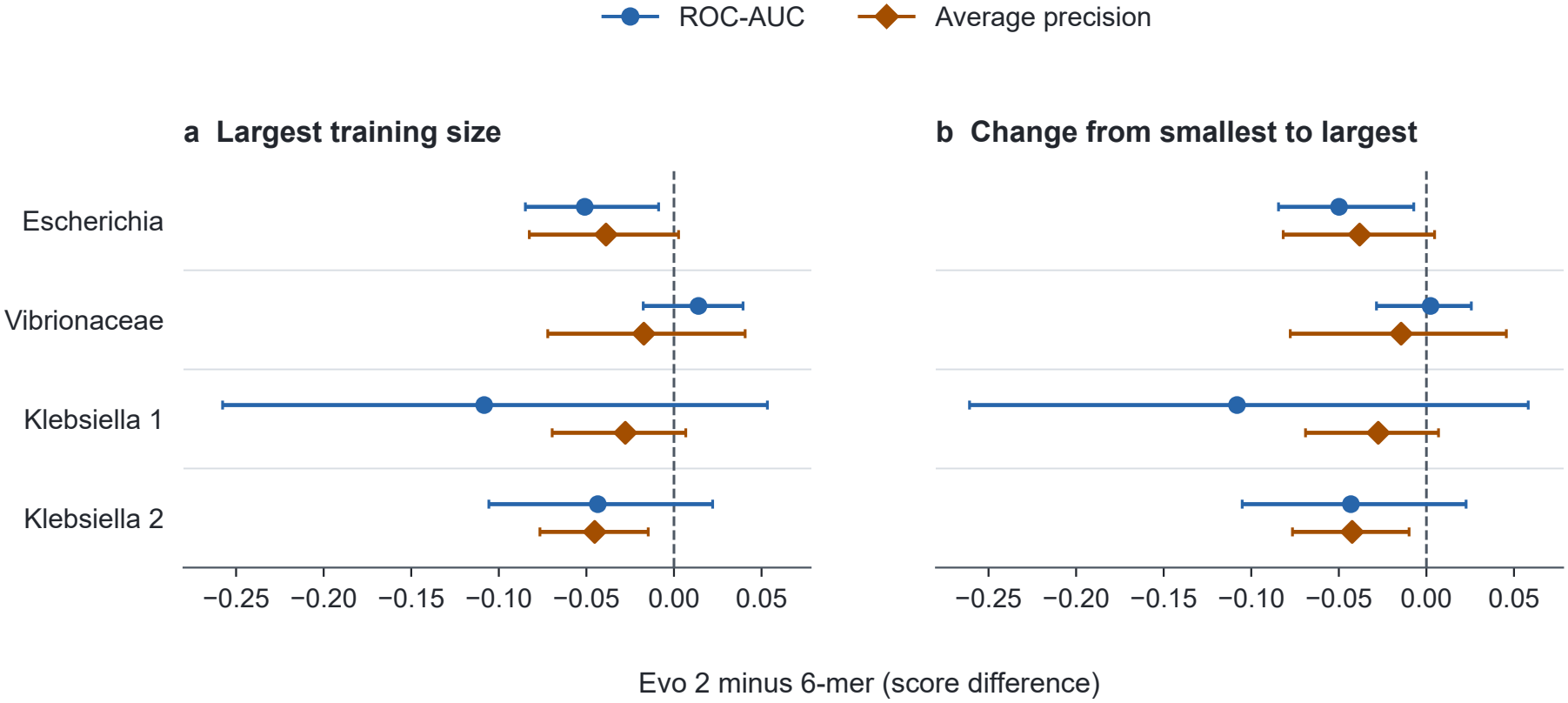
Matched Evo 2 minus 6-mer differences. a, Difference at the largest training size. Negative values favor 6-mers. b, Change in that difference from the smallest to the largest training size. Positive values indicate that Evo 2 gained ground relative to 6-mers. Whiskers show descriptive 80% matched sequence-group bootstrap intervals.

In *Escherichia*, host-only pooled ROC-AUC increased from 0.591 to 0.691 across the measured sizes. At the largest size, the gain over this baseline was 0.088 ([0.050, 0.112]) for 6-mers and 0.037 ([*−* 0.013, 0.087]) for Evo 2. In Vibrionaceae, by contrast, host-only pooled ROC-AUC declined monotonically from 0.506 at the smallest training size to 0.425 at the largest (Fig. 2b). Relative to that sub-chance baseline, the largest-size Evo 2 and 6-mer ROC-AUC gains over host-only were

0.231 ([0.165, 0.282]) and 0.217 ([0.174, 0.252]), and their AP gains were 0.198 ([0.045, 0.349]) and 0.215 ([0.044, 0.373]). The host-only ROC-AUC was 0.533 in *Klebsiella* cohort 1 and 0.623 in cohort 2. Both Evo representations had lower point estimates than host-only in cohort 1, and in cohort 2 both 6-mers and Evo 2 were below host-only for ROC-AUC and above it for AP.

The fraction of positive pairs was 20.9% for *Escherichia*, 2.1% for Vibrionaceae and 4.9% and 2.4% for the two *Klebsiella* cohorts. Pooled AP also gave a different ordering of representations in some panels. In Vibrionaceae, NT-50M had the highest pooled AP (0.271), while Evo 1 had the highest pooled ROC-AUC (0.661). In *Klebsiella* cohort 2, 6-mers had the highest pooled AP (0.104), while NT-50M had the highest pooled ROC-AUC (0.648).

### 3.3 Ranking strains within each held-out phage

Ranking strains separately for each held-out phage with both positive and negative outcomes changed the model ordering relative to pooled ROC-AUC in all four cohorts (Table 1). On the *Escherichia* panel (94 eligible phages), mean within-phage ROC-AUC rose from 0.626 to 0.754 for 6-mers and from 0.625 to 0.775 for the host-only baseline between the smallest and largest training sizes. At the largest size, the four sequence representations had mean within-phage ROC-AUCs of 0.703–0.754 and mean APs of 0.375–0.421, compared with an AP of 0.449 for the baseline.

**Table 1.** Performance at the largest training fraction. The three draws coincide within each of five repeats. Bold indicates the highest observed mean in each panel and column. Within-phage ROC-AUC requires both classes and average precision (AP) requires at least one positive. The two criteria yielded the same counts here (94/94, 248/248, 52/59 and 41/46 phage records in panel order). Within-host ROC-AUC averages over eligible fold–strain combinations (Section 3.4).

| Cohort (mean train phages) | Model | Pooled<br>ROC-AUC | Pooled<br>AP | Within-phage<br>ROC-AUC | Within-phage<br>AP | Within-host<br>ROC-AUC |
|---|---|---|---|---|---|---|
| *Escherichia* (75.2) | 6-mer | **0.779** | **0.454** | 0.754 | 0.421 | **0.659** |
|  | NT-50M | 0.755 | 0.443 | 0.709 | 0.386 | 0.653 |
|  | Evo 1 | 0.760 | 0.446 | 0.719 | 0.385 | 0.645 |
|  | Evo 2 | 0.728 | 0.416 | 0.703 | 0.375 | 0.651 |
|  | Host-only | 0.691 | 0.366 | **0.775** | **0.449** | 0.500 |
| Vibrionaceae (198.4) | 6-mer | 0.642 | 0.237 | 0.493 | **0.080** | **0.627** |
|  | NT-50M | 0.657 | **0.271** | 0.509 | 0.074 | 0.610 |
|  | Evo 1 | **0.661** | 0.204 | **0.510** | 0.077 | 0.602 |
|  | Evo 2 | 0.656 | 0.220 | 0.509 | 0.077 | 0.599 |
|  | Host-only | 0.425 | 0.022 | 0.285 | 0.041 | 0.500 |
| *Klebsiella* 1 (47.2) | 6-mer | 0.602 | 0.087 | 0.491 | 0.109 | 0.576 |
|  | NT-50M | **0.603** | **0.096** | 0.470 | **0.124** | **0.580** |
|  | Evo 1 | 0.495 | 0.061 | **0.501** | 0.108 | 0.484 |
|  | Evo 2 | 0.494 | 0.059 | 0.496 | 0.110 | 0.507 |
|  | Host-only | 0.533 | 0.054 | 0.471 | 0.093 | 0.500 |
| *Klebsiella* 2 (36.8) | 6-mer | 0.620 | **0.104** | 0.598 | **0.226** | 0.618 |
|  | NT-50M | **0.648** | 0.077 | 0.627 | 0.143 | **0.632** |
|  | Evo 1 | 0.638 | 0.072 | 0.585 | 0.141 | 0.627 |
|  | Evo 2 | 0.576 | 0.059 | 0.578 | 0.166 | 0.585 |
|  | Host-only | 0.623 | 0.036 | **0.662** | 0.113 | 0.500 |

The host-only baseline likewise led on within-phage ROC-AUC in *Klebsiella* cohort 2 (41 of 46 phages eligible, 0.662 versus 0.578–0.627 across sequence models), although sequence models achieved higher within-phage AP (0.141–0.226 versus 0.113). In Vibrionaceae (248 eligible phages) and *Klebsiella* cohort 1 (52 of 59 phages eligible), all four sequence representations had mean within-phage ROC-AUC near 0.50 at the largest size (0.493–0.510 and 0.470–0.501, respectively).

In Vibrionaceae, the widening gap between 6-mers and the host-only baseline reflected mainly a decline in baseline performance. From the smallest to the largest training size, mean within-phage ROC-AUC fell from 0.481 to 0.285 for the baseline, while the 6-mer score remained close to chance throughout (0.484 at the smallest size and 0.493 at the largest).

### 3.4 Ranking held-out phages within each bacterial strain

For a given strain within a fold, the host-only baseline assigned the same score to every held-out phage, so its ROC-AUC was 0.500 at every training size. On the *Escherichia* panel, mean within-host ROC-AUC for 6-mers rose from 0.510 to 0.659 between the smallest and largest training sizes.

At the largest training fraction, all four sequence representations had mean within-host ROC-AUC above 0.5 on three panels (Table 1). From the smallest to the largest fraction, the range across representations shifted from 0.504–0.514 to 0.645–0.659 in *Escherichia*, from 0.518–0.521 to 0.599–0.627 in Vibrionaceae and from 0.503–0.507 to 0.585–0.632 in *Klebsiella* cohort 2. In *Klebsiella* cohort 1, the largest-fraction means were 0.576 for 6-mers and 0.580 for NT-50M, while Evo 1 and Evo 2 remained near chance (0.484 and 0.507). Frozen Evo 2 had a lower mean than 6-mers in each panel.

Eligibility varied substantially. The mean numbers of eligible fold–strain combinations per repeat at the largest fraction were 1,442.4 of 1,935 (74.5%) for *Escherichia*, 441.6 of 1,395 (31.7%) for Vibrionaceae, 119.8 of 310 (38.6%) for *Klebsiella* cohort 1 and 120.4 of 690 (17.4%) for cohort 2. Each strain contributes five possible combinations, so these percentages cannot be read as the fraction of distinct strains represented.

## 4 Discussion

The same predictions gave different answers depending on what was ranked. In *Escherichia*, 6-mers had the highest pooled ROC-AUC, but the host-only baseline had the highest mean ROC-AUC when ranking strains separately for each phage. The same baseline led on within-phage ROC-AUC in *Klebsiella* cohort 2. In Vibrionaceae and *Klebsiella* cohort 1, mean within-phage ROC-AUC for the sequence representations was near 0.5. The converse comparison, ranking phages for a fixed strain, gave mean ROC-AUCs of 0.585–0.659 across three panels. These estimates apply only to eligible fold–strain combinations. They do not establish which comparisons account for the differences in pooled ROC-AUC.

Each additional phage assayed against a fixed panel provides another observation of each strain’s susceptibility and another genome with a measured outcome profile. On the *Escherichia* panel, the gain in mean within-phage ROC-AUC was at least as large for the host-only baseline as for 6-mers. The gain in within-host ROC-AUC for 6-mers could reflect differences in the breadth of phage activity across the panel, specific phage–strain associations, or both. The present analysis cannot distinguish these possibilities.

The Vibrionaceae panel illustrates why the baseline itself needs to be tracked across training sizes. At the largest size, its ROC-AUC was 0.425 across pooled pairs and 0.285 within phages. The selection of strains with at least one positive result and the low overall prevalence of positives may help explain these values [2]. A strain selected for susceptibility may have no positive records in a training fold if all its positives belong to held-out groups. We did not isolate the contribution of this mechanism.

For a bacterial strain with no prior assay results, the historical susceptibility estimate that proved competitive on the *Escherichia* panel is unavailable. This raises two questions. How well can models that use both phage and bacterial genomes rank candidate phages for a previously unseen strain? How does that performance change with the number of phages and the number of bacterial strains assayed?

Pooled ROC-AUC increased from the smallest to the largest training fraction for all four representations on three panels. At the largest fraction, frozen Evo 2 had a slightly higher pooled ROC-AUC than 6-mers in Vibrionaceae (difference +0.014, descriptive interval spanning zero) and lower point estimates on the other three panels. It also had lower point estimates than NT-50M and Evo 1 on all four panels. The comparison does not isolate the effects of supervised sample size, model architecture, representation dimensionality or pooling. The results describe these particular frozen representations under a shared predictor.

The endpoint also matters. Layton et al. evaluated mutation viability in model phages [13]. Our outcomes are assay-derived labels for pairs of whole phage isolates and bacterial strains. The different endpoints preclude a direct comparison of ROC-AUC values.

Extrapolation beyond the observed training sizes was highly sensitive to assumptions. Even the lowest target ROC-AUC (0.80) was above the highest observed endpoint (0.779). All 96 central cohort-specific estimates under the ceiling-of-one scenario lay beyond their observed training ranges. Changing the assumed ceiling, fitted subset or shared-rate constraint substantially altered the estimates (Supplement A). We therefore interpret the projections as a sensitivity analysis and draw no sample-size recommendations from them.

## 5 Limitations

These retrospective panels differ in assay definitions, selection criteria and positive prevalence. The two *Klebsiella* collections share a data source, and the full cohort 2 matrix includes initial isolation pairs. A positive assay label need not imply productive infection. The fixed-panel design restricts inference to previously assayed strains and leaves generalization to unseen strains untested. The metrics describe ranking, without measuring probability calibration or quantitative infection strength. Within-host ROC-AUC excludes fold–strain combinations with only one outcome class. This restriction affected coverage most in *Klebsiella* cohort 2, where fewer than one in five combinations contributed. Differences in eligibility limit comparisons between panels.

Grouping related sequences reduces the risk of overlap between supervised training and test sets under the chosen distance criterion. Duplicate records still contribute separately to record-weighted summaries. Transfer to more distant phage lineages remains untested, and overlap with the models’ pretraining corpora was unaudited. We evaluated only the selected frozen layers, pooling scheme and shared predictor settings.

The paired intervals describe variation conditional on these panels and saved fits for selected pooled contrasts. They do not measure uncertainty in the within-phage or within-host rankings. Pooled ROC-AUC includes comparisons between scores obtained from different cross-validation folds and may therefore be influenced by between-fold differences in score distributions. The repeated splits reuse the same records, and small differences in point estimates should be interpreted cautiously. The six training fractions provide limited evidence for long-range extrapolation (Supplement A).

## 6 Conclusion

On three of four bacterial panels, all four sequence representations yielded higher mean pooled ROC-AUC at the largest training size than at the smallest. Higher pooled ROC-AUC did not consistently translate into better strain ranking for a given phage. Within the observed training range, frozen genome-averaged Evo 2 embeddings showed no consistent advantage over 6-mer composition. The projections were too sensitive to modelling assumptions to establish how many labelled phages would be needed to reach the target pooled ROC-AUC values.

## Data and code availability

The original assay data are available through the studies and repositories described in Section 2.1 [1, 2, 3, 4, 8, 9, 10]. Zenodo has reserved DOI 10.5281/zenodo.25523063 for the archive of the analysis code, curated labels and derived results. The archive remains unpublished.

## Declarations

### Author contributions

Jonas Fernbach conceived and designed the study, formulated the research questions, defined the analytical strategy, directed the computational analyses, verified the analytical outputs, interpreted the results, and developed the scientific narrative. He critically reviewed and revised the manuscript and takes responsibility for the work.

### AI assistance

Generative AI tools, primarily OpenAI Codex, were used extensively throughout the study to assist with methodological refinement, data acquisition and curation, code development and execution, statistical analysis, visualization, literature review, and manuscript drafting and revision. Additional manuscript preparation and critical review involved Claude Code and Google Antigravity. All analytical outputs were personally reviewed by the author, who determined the scientific interpretation and conclusions and takes full responsibility for the manuscript.

## A Sensitivity of data-size projections

### A.1 Projection methods

We fitted the six observed mean pooled ROC-AUC points within each cohort and representation by least squares under the fixed-ceiling model

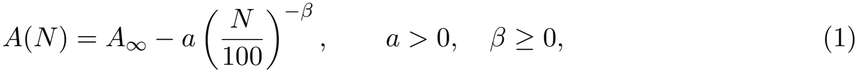

where *N* counts labelled training phages. Reference fits use *A*_∞_ = 1. We examined ceilings of 0.90,

0.95 and 0.99 and compared fits to all six sizes with fits to the largest four. To assess short-range agreement, we fitted the smallest four points and compared predictions at the two largest observed sizes with their observed values. The follow-up audit also evaluated a constant comparator set to the fourth observed ROC-AUC and counted observed declines between adjacent sizes. For a finite positive exponent and a target *t < A*_∞_, the fitted curve implies *N*_*t*_ = 100[*a/*(*A*_∞_ *− t*)]^1*/β*^ . A target at or above the ceiling has no finite crossing. The analysis treated exponents below 10^*−*6^ as effectively zero for target estimation. We refitted bootstrap curves and retained non-finite target estimates in the empirical percentile summaries. The audit counted central estimates lying within the observed training ranges for targets of 0.80, 0.85, 0.90, 0.95, 0.97 and 0.99.

A shared-rate scenario fitted a common *β* across cohorts separately for each representation, with a cohort-specific amplitude *a* and ceiling of one. The two *Klebsiella* cohorts each received half the weight of the *Escherichia* and Vibrionaceae cohorts, so the three bacterial systems had equal total weight. This model combines estimated curves from separate cohort predictors. Forward scenarios evaluated the fitted curves at sizes from 10^3^ through 10^10^ labelled phages. Converting a phage count to an interaction label count assumes every phage is measured against every strain in the same panel.

### A.2 Projection results

With a ceiling of one, the cohort-specific *Escherichia* fits implied approximately 2,750 labelled training phages for 6-mers and 35,700 for Evo 2 to reach a pooled ROC-AUC of 0.90 (Fig. S1). The corresponding conditional 10th-to-90th percentile ranges span about 800 to 40,200 phages and 2,500 to 268 million phages, respectively. The point estimates and their long upper tails concern a cohort whose largest observed fit averaged 75.2 phages. At an assumed ceiling of 0.95 the point estimates changed to about 8,430 and 188,000. At a ceiling of 0.90, reaching 0.90 had no finite solution. Across the four cohorts and representations, zero of the 96 central cohort-specific estimates under the ceiling-of-one reference scenario fell within the respective observed training ranges.

The projection audit found at least one adjacent decline in 6 of 16 observed curves and reproduced the original backtest errors for all 16. Fitting the smallest four sizes and predicting the largest two yielded a median maximum absolute ROC-AUC error of 0.030 across curves (range 0.004 to 0.074). The fourth-point constant comparator yielded a median of 0.042 on the same error measure. This backtest concerns two sizes within each measured range and gives little evidence about performance far beyond it. Fitting just the largest four *Escherichia* points changed *β* from 0.219 to 0.225 for 6-mers and from 0.154 to 0.081 for Evo 2.

In the shared-rate model the fitted exponents were 0.119 for 6-mers and 0.090 for Evo 2, with corresponding *Escherichia* target estimates of about 203,000 and 7.48 million phages at ROC-AUC 0.90. Shared-rate estimates for the other representations also changed substantially (Fig. S1). The full scenario grid extends to ten billion phages to illustrate the behavior of the assumed curves. This extrapolation depends on the ceiling, the functional form, and the observed data used to estimate the rate.

**Figure S1:**
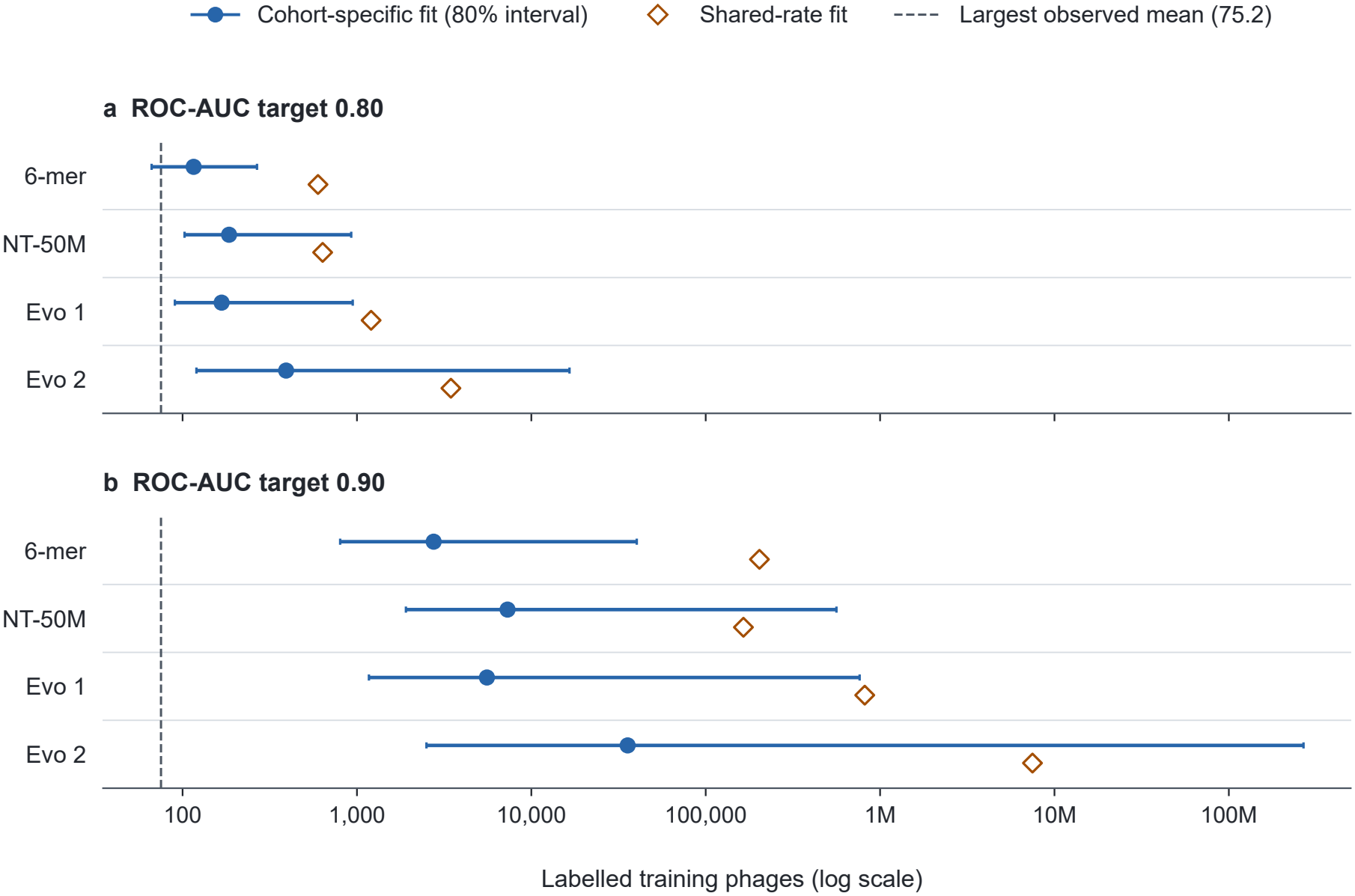
Conditional *Escherichia* training-size projections at an assumed ROC-AUC ceiling of one. a, ROC-AUC target 0.80. b, ROC-AUC target 0.90. Whiskers show the 10th to 90th percentiles for the cohort-specific fits. The dashed line marks the largest observed mean training size of 75.2 phages. All point estimates lie beyond that size. The horizontal axis is logarithmic.

